# Endothelial TRPV4 couples mechanotransduction and autophagy to restrain pathological angiogenesis

**DOI:** 10.64898/2026.12.17.774915

**Authors:** Venkatesh Katari, Narendra Kondapalli, Sailaja Paruchuri, Charles Thodeti

**Author notes:** Address all Correspondence to: Charles K. Thodeti, PhD, Department of Physiology and Pharmacology, The University of Toledo College of Medicine, and Life Sciences, 3000 Arlington Ave, Toledo, OH, 43614, USA.

## Abstract

Endothelial mechanotransduction is essential for vascular homeostasis, yet the mechanisms linking mechanical signaling to autophagy and angiogenic organization remain poorly understood. Here, we identify the mechanosensitive ion channel TRPV4 as a critical regulator of endothelial autophagy and vascular organization. TRPV4 depletion in human microvascular endothelial cells decreased LC3B abundance, enhanced nuclear localization of Yes associated protein (YAP), and disrupted AMPK/mTOR signaling, implicating TRPV4 in the coordination of mechanotransduction and autophagy associated pathways. Pharmacological inhibition of YAP signaling with verteporfin restored LC3B abundance and modulated the expression of autophagy related genes. Furthermore, mTOR inhibition with rapamycin improved endothelial network formation and attenuated excessive vascular sprouting, suggesting a functional link between autophagy associated signaling and angiogenic organization. Consistent with these findings, both global and inducible endothelial specific deletion of TRPV4 enhanced tumor growth. Verteporfin treatment reduced tumor burden in both models and, in global TRPV4 deficient tumors, increased LC3B abundance, decreased VEGFR2 expression, and enhanced pericyte coverage, indicating improved vascular organization. Collectively, these findings identify TRPV4 as an important regulator of endothelial autophagy associated signaling and angiogenic homeostasis, potentially involving YAP and AMPK/mTOR pathways. Our results further suggest that disruption of TRPV4 dependent mechanotransduction contributes to aberrant tumor vascular organization and that pharmacological modulation of these pathways may offer a strategy to improve vascular homeostasis in tumors.

## Introduction

Endothelial cells continuously integrate biochemical and mechanical cues to maintain vascular homeostasis and coordinate angiogenesis [1–3]. Disruption of endothelial homeostasis contributes to pathological angiogenesis, a defining feature of the tumor microenvironment characterized by excessive vascular growth, disorganized vascular networks, and inadequate pericyte coverage [4]. Autophagy, a conserved lysosome-dependent degradation pathway, maintains cellular homeostasis by removing damaged organelles and proteins and facilitating cellular adaptation to metabolic and environmental stress [5]. Emerging evidence indicates that autophagy also regulates endothelial function, angiogenesis, and vascular remodeling [1–3]. However, how endothelial cells couple extracellular mechanical cues to the autophagic machinery and how disruption of this regulatory mechanism contributes to pathological angiogenesis remain poorly understood.

Transient receptor potential vanilloid 4 (TRPV4) is a mechanosensitive, calcium-permeable ion channel that regulates endothelial responses to extracellular matrix stiffness, mechanical deformation, and hemodynamic forces [6–9]. We previously demonstrated that loss of TRPV4 promotes abnormal angiogenesis and tumor progression, characterized by increased vascular density and reduced pericyte coverage [8,10]. Furthermore, we identified a non-canonical mechanotransduction pathway through which TRPV4 regulates endothelial angiogenesis by modulating Yes-associated protein (YAP) and vascular endothelial growth factor receptor 2 (VEGFR2) signaling [7,11,12]. YAP integrates extracellular mechanical signals with transcriptional programs governing cellular growth and tissue remodeling [13]. Although accumulating evidence suggests an interplay between YAP signaling and autophagy [14,15], whether mechanosensitive ion channels coordinate these cellular processes in the vascular endothelium remains unknown. It is unclear whether TRPV4-dependent regulation of autophagy contributes to VEGFR2 homeostasis and the maintenance of organized vascular networks.

Here, we identify TRPV4 as a key regulator of endothelial autophagy and angiogenic organization through YAP and AMPK/mTOR signaling. We further demonstrate that TRPV4 deficiency promotes tumor growth and vascular abnormalities, which can be attenuated by pharmacological modulation of these pathways, highlighting a potential therapeutic strategy for pathological angiogenesis.

## Results

### TRPV4 depletion reduces autophagosome-associated LC3B and promotes nuclear YAP accumulation in human endothelial cells

We previously demonstrated that the mechanosensitive ion channel TRPV4 regulates endothelial angiogenesis through non-canonical activation of YAP and VEGFR2 [7,12]. However, whether TRPV4-mediated mechanotransduction regulates endothelial autophagy and its contribution to angiogenesis remains unknown. To address this question, we depleted TRPV4 in human microvascular endothelial cells (HMEC-1 cells) using small interfering RNA (siRNA), which resulted in an approximately 85% reduction in TRPV4 mRNA expression compared with control siRNA-transfected cells (Fig. 1A). Immunofluorescence analysis revealed abundant LC3B-positive puncta in control endothelial cells, whereas TRPV4 depletion significantly reduced LC3B puncta intensity (Fig. 1B and 1C). Notably, the reduction in LC3B puncta was accompanied by increased nuclear accumulation of YAP, with the proportion of cells exhibiting nuclear YAP increasing from approximately 20% to 80% following TRPV4 knockdown (Fig. 1B and 1D). Consistent with these observations, immunoblot analysis revealed reduced LC3B-II protein abundance and decreased phosphorylation of YAP at serine 127 (S127), supporting enhanced nuclear localization of YAP in TRPV4-depleted endothelial cells (Fig. 1E and 1F). Furthermore, TRPV4 knockdown increased the mRNA expression of the autophagy-associated cargo receptor SQSTM1 (p62) by approximately 1.9-fold relative to control cells (Fig. S1), providing additional evidence of altered autophagy-related gene expression.

**Fig. 1.**
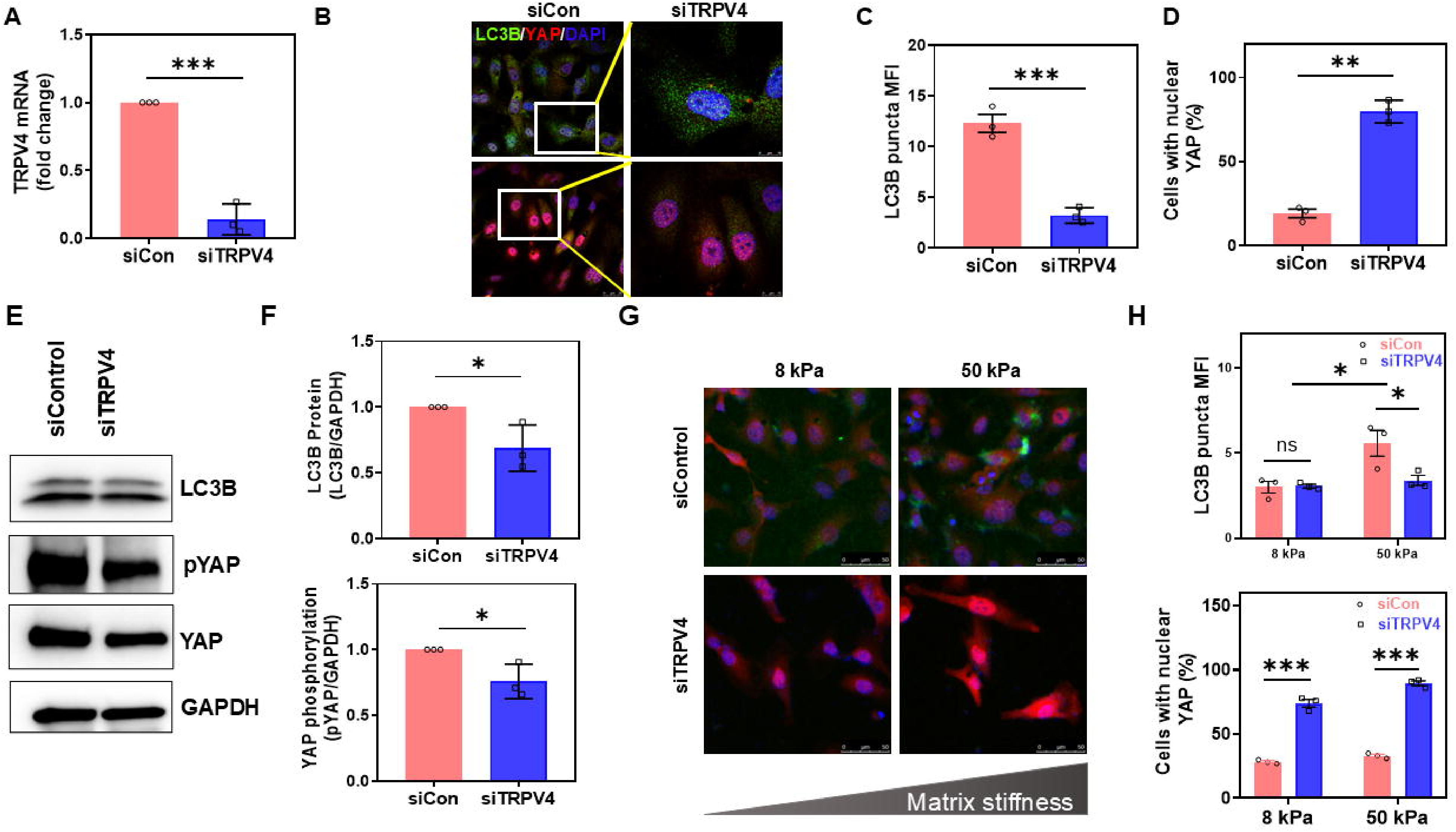
TRPV4 depletion alters autophagosome-associated LC3B abundance and promotes nuclear YAP accumulation in a matrix stiffness-dependent manner. A. Quantification of TRPV4 mRNA expression in HMEC-1 cells transfected with control (siCon) or TRPV4-targeting siRNA (siTRPV4). B. Representative immunofluorescence images showing LC3B (green), YAP (red), and nuclei (DAPI, blue) in control and TRPV4-depleted endothelial cells. Scale bar: 25 μm. Boxed regions are shown at higher magnification in the right panels. Scale bar: 10 μm. C. Quantification of LC3B puncta mean fluorescence intensity (MFI). D. Percentage of endothelial cells exhibiting nuclear YAP localization. E Representative immunoblots showing LC3B, phosphorylated YAP (pYAP), total YAP, and GAPDH. F. Densitometric quantification of LC3B and pYAP normalized to total YAP. G. Representative immunofluorescence images of LC3B and YAP in control and TRPV4-depleted endothelial cells cultured on 8- and 50-kPa substrates. Scale bar: 50 μm. H. Quantification of LC3B puncta MFI and the percentage of cells exhibiting nuclear YAP localization. Three data points per group are indicated independent experiments. Two-tailed one-sample *t*-test (A and F); two-tailed Student’s *t*-test (C and D); two-way ANOVA followed by Bonferroni’s multiple comparisons test (H). \**p* < 0.05, \*\**p* < 0.01, \*\*\**p* < 0.001; ns, not significant.

Given that TRPV4 and YAP are mechanosensitive regulators of endothelial function, we next investigated whether extracellular matrix stiffness influences TRPV4-dependent regulation of autophagy. To determine whether extracellular matrix stiffness influences TRPV4 channel activity, we measured GSK1016790A-induced calcium responses in endothelial cells cultured on substrates with elastic moduli of 8, and 50 kPa. GSK1016790A induced calcium influx increased with matrix stiffness, with significantly greater responses on 50 kPa substrates, indicating stiffness dependent regulation of TRPV4 activity (Fig. S2 A, B). To determine whether matrix stiffness influences endothelial autophagy and YAP signaling, we cultured endothelial cells on 8 and 50 kPa substrates and assessed LC3B puncta and nuclear YAP localization. TRPV4 depletion significantly reduced LC3B puncta on both 8 and 50 kPa substrates compared to siControl cells, while enhancing nuclear YAP accumulation with the strong accumulation observed on 50 kPa (Fig. 1G, H). Together, these findings suggest that TRPV4 regulates matrix stiffness dependent endothelial autophagy associated responses and reveal an inverse relationship between LC3B abundance and nuclear YAP accumulation

### Verteporfin restores autophagy associated responses in TRPV4 deficient endothelial cells

The reduced LC3B abundance and increased nuclear YAP accumulation following TRPV4 depletion suggested that dysregulated YAP signaling contributes to altered endothelial autophagy. To investigate this relationship, we performed RNA sequencing in control, TRPV4 depleted, and verteporfin treated TRPV4 depleted endothelial cells. Transcriptomic analysis revealed altered expression of genes involved in autophagy initiation, autophagosome formation, elongation, and maturation following TRPV4 depletion. Notably, verteporfin, an inhibitor of YAP associated transcriptional activity [15], restored the expression of a subset of these genes (Fig. 2A).

**Fig. 2.**
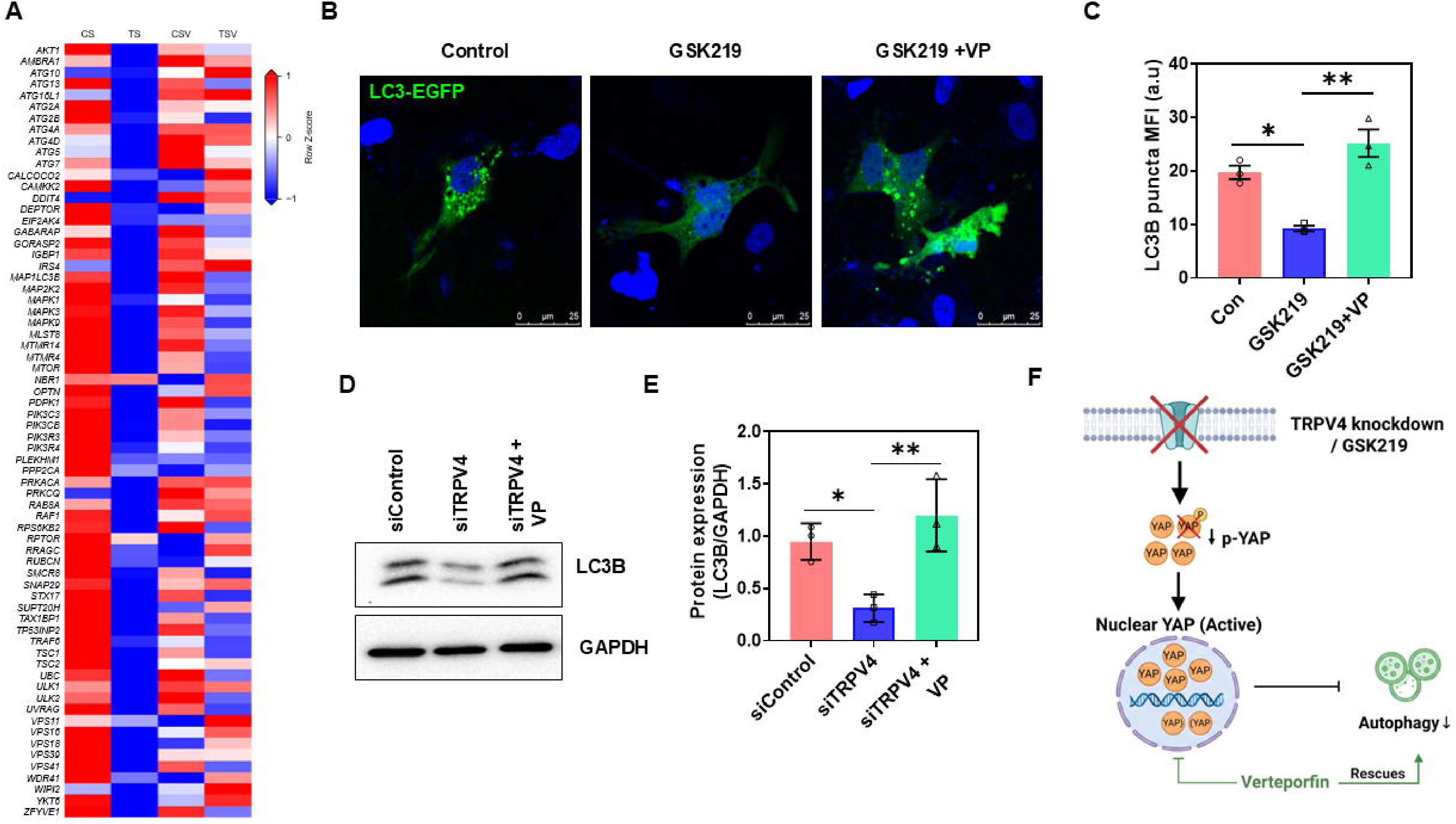
Verteporfin restores LC3-associated responses following TRPV4 inhibition. A. Heatmap showing relative expression of autophagy-related genes in control, TRPV4-depleted, and verteporfin (VP)-treated TRPV4-depleted HMEC-1 cells. Gene expression is presented as row Z-scores. B. Representative fluorescence images of LC3-EGFP-expressing endothelial cells treated with vehicle, GSK2193874 (GSK219), or GSK2193874 plus VP. Scale bar: 25 μm. C. Quantification of LC3-positive puncta MFI. D. Representative immunoblots showing LC3B and GAPDH expression in siControl, siTRPV4, and siTRPV4 plus VP-treated endothelial cells. E. Densitometric quantification of LC3B normalized to GAPDH. F. Schematic illustrating the proposed regulation of endothelial autophagy by TRPV4-dependent YAP signaling. Three data points per group are indicated independent experiments. One-way ANOVA followed by Bonferroni’s multiple comparisons test. \**p* < 0.05, \*\**p* < 0.01.

Analysis of 168 autophagy-related genes revealed that 93 genes were downregulated following TRPV4 depletion, while 105 genes were upregulated following verteporfin treatment in TRPV4-depleted endothelial cells. Of these, 68 genes exhibited reciprocal expression changes, indicating that verteporfin counteracted the downregulation of approximately 73% of the autophagy-related genes suppressed following TRPV4 depletion (Fig. S3A). Consistent with these observations, gene set enrichment analysis revealed negative enrichment of autophagy and autophagosome assembly pathways following TRPV4 depletion, with normalized enrichment scores (NES) of −1.56 and −1.77, respectively. Verteporfin treatment shifted these pathways toward positive enrichment (NES = +1.01 and +1.52, respectively). In parallel, the conserved YAP transcriptional signature shifted from positive enrichment following TRPV4 depletion (NES = +1.33) to negative enrichment following verteporfin treatment (NES = −1.42) (Fig. S3D).

To assess functional consequences, we monitored GFP tagged LC3 puncta in HMEC 1 cells following pharmacological inhibition of TRPV4 with GSK2193874. Consistent with TRPV4 knockdown, GSK2193874 reduced LC3 puncta, whereas verteporfin restored their intensity (Fig. 2B, C). Similarly, immunoblot analysis confirmed that verteporfin reversed the reduction in LC3B protein abundance induced by TRPV4 knockdown (Fig. 2D, E). Together, these findings suggest that TRPV4 regulates endothelial autophagy associated responses, at least in part, through YAP signaling, and that verteporfin counteracts these alterations following TRPV4 inhibition or depletion (Fig. 2F).

### TRPV4 regulates AMPK/mTOR signaling in human endothelial cells

To investigate the mechanisms underlying TRPV4 regulation of endothelial autophagy, we examined AMPK and mTOR, key regulators of cellular energy homeostasis and autophagy [16]. TRPV4 depletion reduced AMPK phosphorylation while increasing mTOR phosphorylation relative to their respective total protein levels (Fig. 3A-C), suggesting a shift toward signaling that suppresses autophagy. Notably, treatment with the mTOR inhibitor rapamycin reversed these effects, increasing AMPK phosphorylation and reducing mTOR phosphorylation in TRPV4 deficient endothelial cells (Fig. 3A-C). Supporting these findings, transcriptomic analysis revealed positive enrichment of the mTORC1 signaling gene set following TRPV4 depletion (NES = +1.21), which shifted toward negative enrichment following verteporfin treatment (NES = −1.14) (Fig. S3D). Together, these findings implicate AMPK/mTOR signaling as a potential mechanism linking TRPV4 activity to endothelial autophagy.

**Fig. 3.**
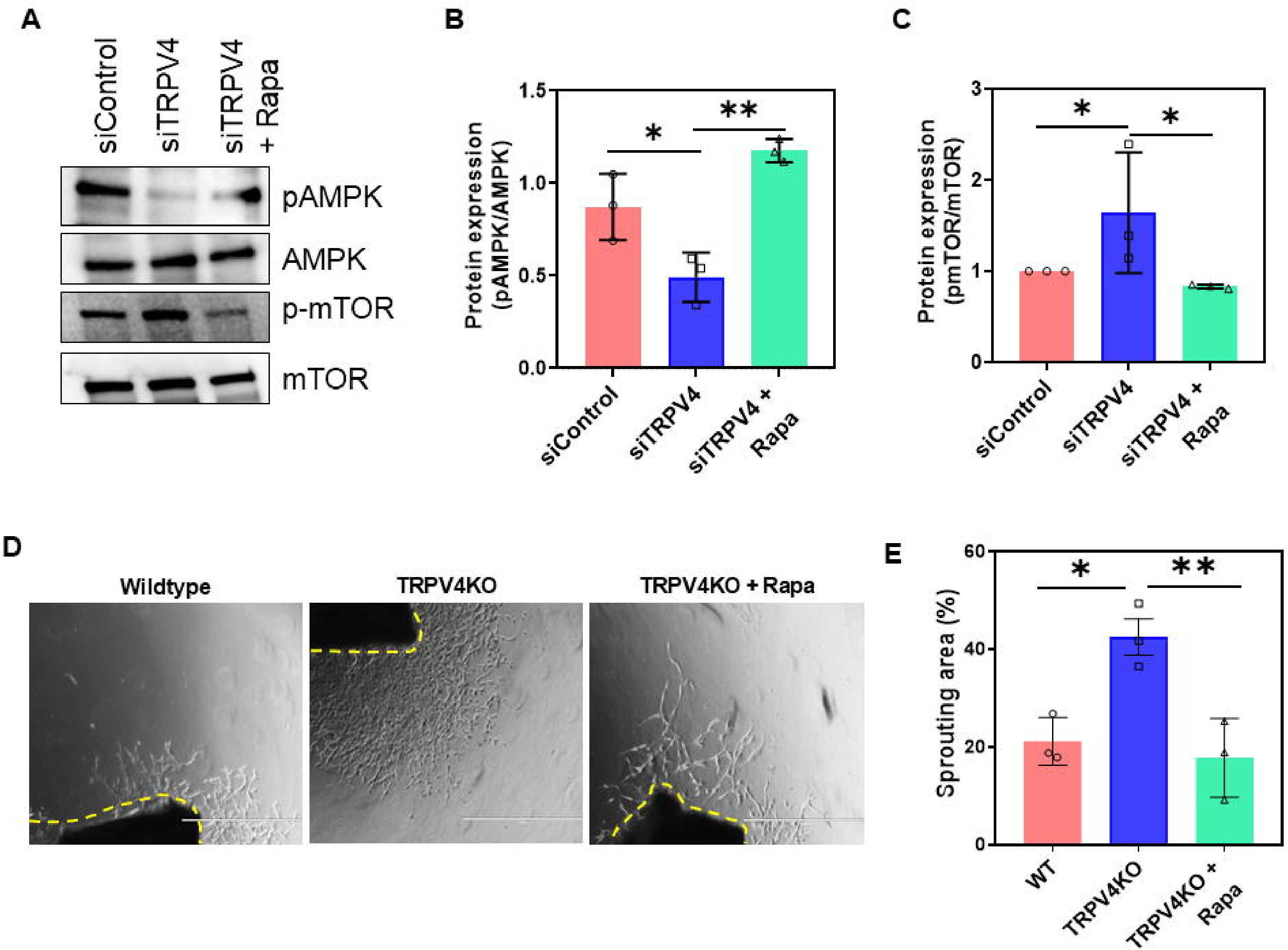
TRPV4 regulates AMPK-mTOR signaling and rapamycin normalizes vascular sprouting in aortic ring assay of TRPV4 KO mice. A. Representative immunoblots showing phosphorylated AMPK (pAMPK), total AMPK, phosphorylated mTOR (p-mTOR), and total mTOR in control, TRPV4-depleted, and rapamycin (Rapa)-treated TRPV4-depleted endothelial cells. B and C. Densitometric quantification of pAMPK normalized to total AMPK and p-mTOR normalized to total mTOR, respectively. D. Representative phase-contrast images of microvascular sprouting from aortic explants isolated from wild-type (WT) and TRPV4 knockout (TRPV4KO) mice, with or without rapamycin treatment as indicated. Yellow dashed lines indicate the boundaries of the aortic explants. Scale bar: 1000 μm. E. Quantification of vascular sprouting area. Three data points per group are indicated independent experiments. One-way ANOVA followed by Bonferroni’s multiple comparisons test. \**p* < 0.05, \*\**p* < 0.01.

### Rapamycin restores angiogenic organization and suppresses excessive vascular sprouting following TRPV4 deficiency

To determine whether TRPV4 dependent autophagy signaling regulates angiogenesis, we first examined angiogenic gene expression and VEGFR2 localization. Transcriptomic analysis revealed increased expression of several angiogenic genes, including FGF1, FGF2, ANGPT4, ANGPTL4, NOS3, PGF, VEGFA, and VEGFD, following TRPV4 depletion. Analysis of 163 proangiogenic genes revealed that 78 genes were upregulated following TRPV4 depletion, whereas 93 genes were downregulated following verteporfin treatment in TRPV4-depleted endothelial cells. Notably, 54 genes exhibited reciprocal expression changes, accounting for approximately 69% of the proangiogenic genes upregulated following TRPV4 depletion (Fig. S3B). Gene set enrichment analysis further revealed a positive enrichment score for the positive regulation of angiogenesis pathway following TRPV4 depletion (NES = +0.84), which shifted toward negative enrichment following verteporfin treatment (NES = −1.50) (Fig. S3D).

Immunofluorescence analysis showed perinuclear association of LC3B-EGFP and VEGFR2-mCherry in control endothelial cells, which was diminished following TRPV4 inhibition. Notably, rapamycin restored LC3B puncta and their perinuclear association with VEGFR2 (Fig. S3E), suggesting a potential role for autophagy associated signaling in VEGFR2 trafficking. Functionally, TRPV4 depletion impaired endothelial network formation and reduced tube length, whereas rapamycin improved network organization and restored tube length (Fig. S4A, B).

To assess vascular sprouting, we examined aortic explants from wild type (WT) and global TRPV4 knockout (TRPV4KO) mice. TRPV4KO explants exhibited excessive sprouting, with an approximately twofold increase in sprouting area compared with WT controls. Rapamycin markedly suppressed this response, restoring sprouting area toward WT levels (Fig. 3D, E). Together, these findings suggest that TRPV4 regulates angiogenic organization through autophagy associated signaling and that mTOR inhibition improves endothelial network formation while limiting excessive vascular sprouting.

### Global and inducible endothelial specific TRPV4 deletion promotes tumor growth that is attenuated by verteporfin

To investigate the role of TRPV4 in tumor progression, we established syngeneic Lewis lung carcinoma (LLC) tumors in wild type (WT) and global TRPV4 knockout (TRPV4KO) mice, followed by verteporfin treatment beginning on day 8 after tumor implantation (Fig. 4A). Consistent with our previous findings [8,10,11], TRPV4KO mice exhibited accelerated tumor growth and increased tumor weight compared with WT controls at day 21 (Fig. 4B,C). Verteporfin significantly reduced tumor weight in TRPV4KO mice but had no significant effect in WT mice, suggesting increased sensitivity of TRPV4 deficient tumors to inhibition of YAP associated signaling.

**Fig. 4.**
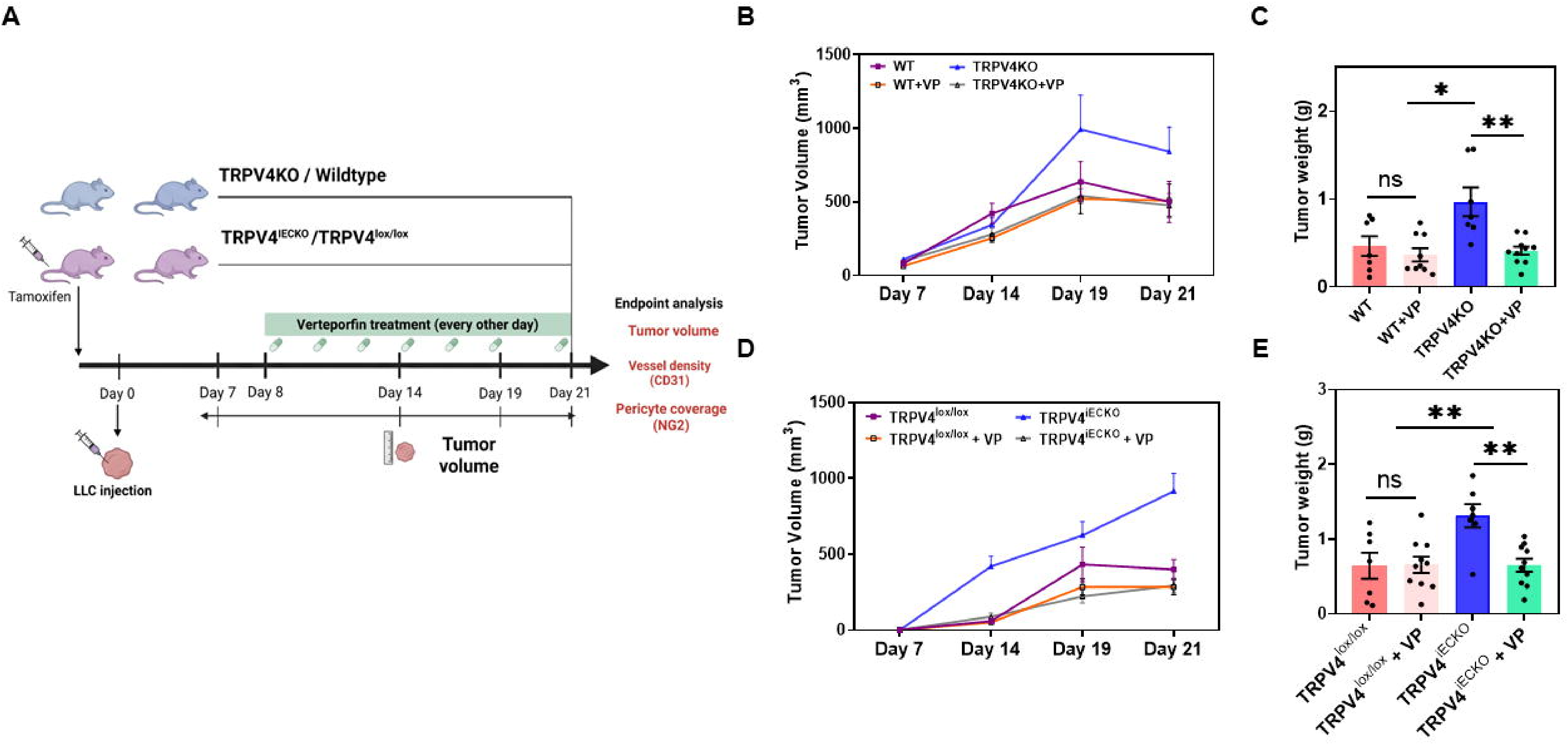
Verteporfin attenuates tumor growth in global and inducible endothelial-specific TRPV4 knockout mice. A. Schematic representation of the experimental protocol for Lewis lung carcinoma (LLC) tumor implantation and verteporfin (VP) treatment in WT, TRPV4KO, TRPV4, and inducible endothelial-specific TRPV4 knockout (TRPV4^iECKO^) and lox control (TRPV4^lox/lox^) mice. VP treatment was initiated on day 8 following tumor implantation and administered every other day until the experimental endpoint. B. Changes in tumor volume in WT and TRPV4KO mice treated with vehicle or VP. C. Quantification of tumor weight at day 21 following LLC implantation. D. Changes in tumor volume in TRPV4 and TRPV4 mice treated with vehicle or VP. E. Quantification of endpoint tumor weight. Two-way repeated-measures ANOVA followed by Bonferroni’s multiple comparisons test (B and D); two-way ANOVA followed by Bonferroni’s multiple comparisons test (C and E). *p < 0.05, **p < 0.01; ns, not significant.

To determine the endothelial contribution to this phenotype, we established LLC tumors in tamoxifen inducible endothelial specific TRPV4 knockout (TRPV4^iECKO^) mice and corresponding floxed controls (TRPV4^lox/lox^). Similar to global TRPV4 deletion, endothelial specific TRPV4 deletion increased tumor volume and weight (Fig. 4D, E). Verteporfin reduced tumor weight in TRPV4iECKO mice but not in floxed controls. Together, these findings identify endothelial TRPV4 as an important regulator of tumor growth and implicate YAP associated signaling in tumor progression following TRPV4 deficiency.

### Verteporfin ameliorates tumor vascular abnormalities associated with TRPV4 deficiency

To determine whether verteporfin influences tumor vascular organization, we assessed vascular density and pericyte coverage using CD31 and NG2 immunostaining. Tumors from TRPV4KO mice exhibited increased vascular density and reduced pericyte coverage compared with WT controls, indicating excessive angiogenesis and impaired vessel maturation (Fig. 5A-C). Verteporfin significantly reduced vascular density and increased pericyte coverage from approximately 47% to 92% in TRPV4KO tumors, without significant effects in WT tumors (Fig. 5A-C).

**Fig. 5.**
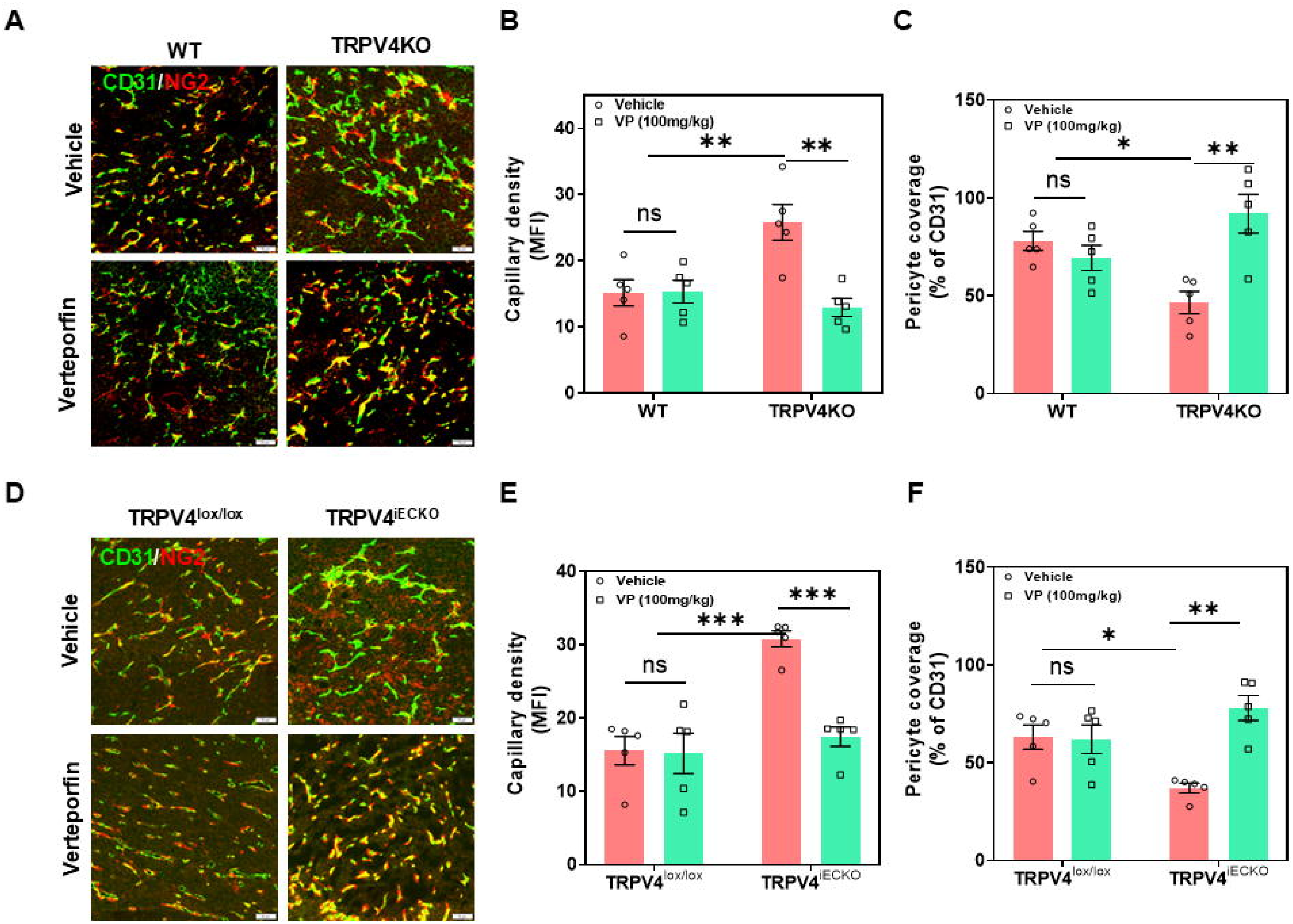
Verteporfin ameliorates vascular abnormalities in TRPV4-deficient tumors. A. Representative immunofluorescence images of tumor sections from WT and TRPV4KO mice treated with vehicle or verteporfin (VP; 100 mg/kg, every other day, intraperitoneal), stained for the endothelial marker CD31 (green) and the pericyte-associated marker NG2 (red). B. Quantification of capillary density expressed as CD31 mean fluorescence intensity (MFI). C. Quantification of NG2-positive pericyte coverage expressed relative to CD31. D. Representative CD31 and NG2 immunofluorescence images of tumor sections from TRPV4 and TRPV4 mice treated with vehicle or VP. E, and F. Quantification of capillary density and pericyte coverage, respectively. Scale bars: 50 μm. Five data points per group are represent independent tumor from each mouse. Two-way ANOVA followed by Bonferroni’s multiple comparisons test. *p < 0.05, **p < 0.01, ***p < 0.001; ns, not significant.

Consistent with these vascular changes, TRPV4KO tumors exhibited reduced LC3B abundance and increased VEGFR2 expression, both of which were reversed by verteporfin treatment (Fig. S5A-C). Similarly, tumors from TRPV4iECKO mice showed increased vascular density and reduced pericyte coverage compared with floxed controls. Verteporfin treatment was associated with lower vascular density and greater pericyte coverage in TRPV4iECKO tumors, although these preliminary observations require further validation (n = 2 per group; Fig. 5D-F).

Collectively, these findings suggest that endothelial TRPV4 regulates tumor vascular organization through pathways involving YAP signaling and autophagy associated responses. TRPV4 deficiency is associated with increased VEGFR2 expression, excessive angiogenesis, impaired pericyte coverage, and accelerated tumor growth, whereas verteporfin attenuates these abnormalities, highlighting the potential relevance of the TRPV4/YAP/autophagy signaling axis in tumor vascular homeostasis (Fig. 6).

**Fig. 6.**
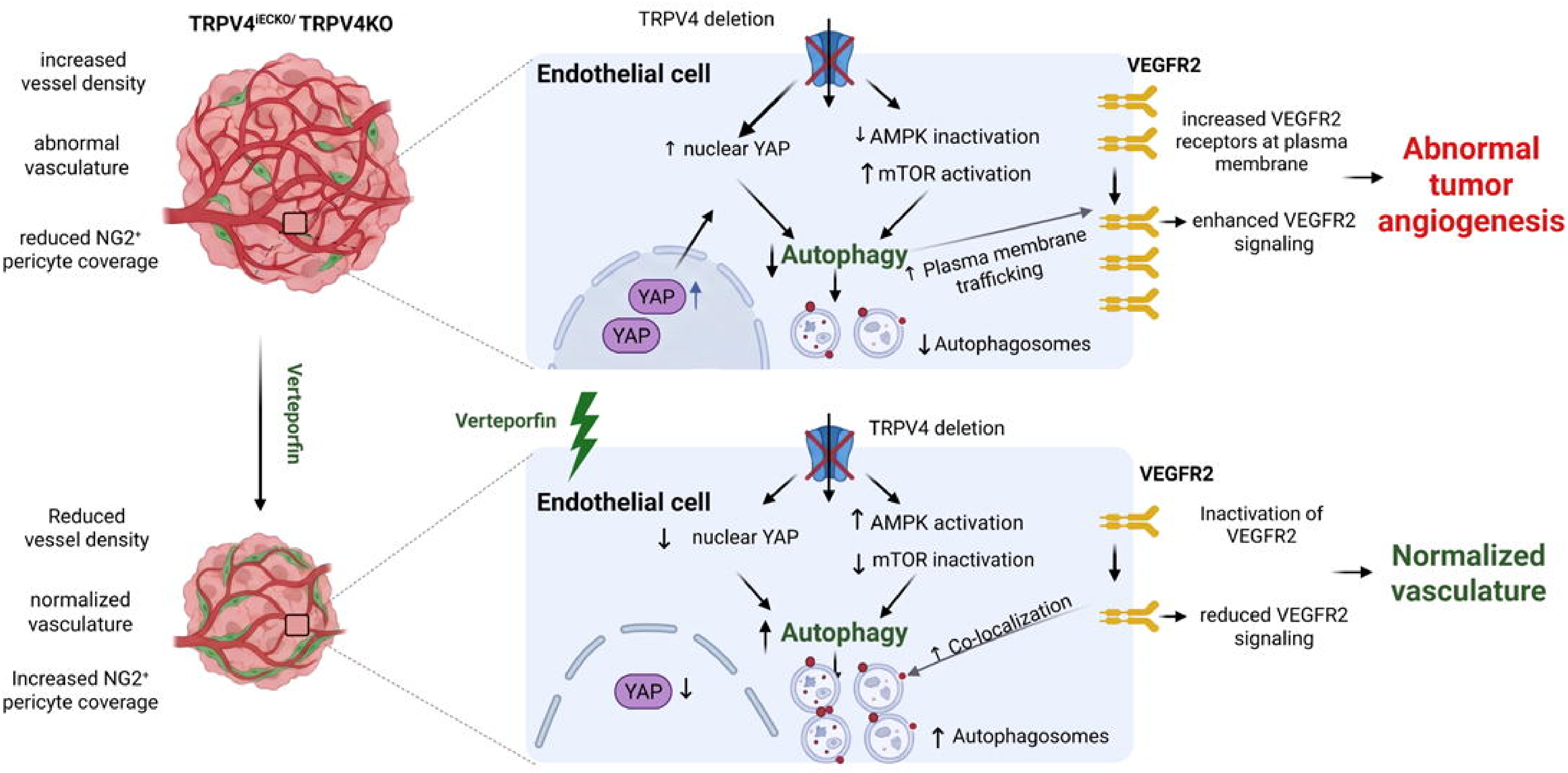
Proposed model of TRPV4-dependent regulation of tumor angiogenesis. Schematic illustrating the proposed mechanism by which endothelial TRPV4 regulates autophagy-associated signaling and tumor vascular organization. TRPV4 deficiency promotes nuclear accumulation of YAP and alters AMPK-mTOR signaling, accompanied by reduced autophagosome-associated LC3B abundance and increased VEGFR2 abundance. These alterations are associated with abnormal tumor angiogenesis, increased vascular density, and reduced pericyte coverage. Pharmacological inhibition of YAP-associated signaling with verteporfin restores LC3B abundance, reduces VEGFR2 expression, and improves structural features of tumor vascular organization.

## Discussion

In this study, we identify TRPV4 as a regulator of endothelial autophagy associated signaling and angiogenic homeostasis. TRPV4 deficiency reduces LC3B abundance, promotes nuclear YAP accumulation, and alters AMPK/mTOR signaling in human microvascular endothelial cells. Furthermore, TRPV4 contributes to the enhancement of LC3B-associated responses under increased matrix stiffness. Transcriptomic analyses reveal reciprocal regulation of autophagy-related and proangiogenic gene expression following TRPV4 depletion and verteporfin treatment. Pharmacological inhibition of YAP associated signaling restores LC3B abundance and autophagy related gene expression, whereas mTOR inhibition improves endothelial network formation and suppresses excessive vascular sprouting. Importantly, global and inducible endothelial specific TRPV4 deletion promotes tumor growth, which is attenuated by verteporfin. These findings reveal a previously unrecognized functional relationship between TRPV4 dependent mechanotransduction, endothelial autophagy, and pathological angiogenesis.

A key finding is that TRPV4 regulates endothelial responses to extracellular matrix stiffness. Increasing matrix stiffness reduced LC3B puncta in control endothelial cells, whereas TRPV4 depletion diminished LC3B abundance even on compliant substrates and promoted nuclear YAP accumulation under both compliant and stiff conditions. These observations suggest that TRPV4 maintains endothelial autophagy associated responses to mechanical cues, while its loss partially mimics the effects of matrix stiffening. Given the prominent extracellular matrix remodeling and stiffening within tumors [17], disruption of TRPV4 signaling may contribute to endothelial dysfunction during pathological angiogenesis. Consistent with our observations, matrix stiffness has been linked to YAP dependent autophagy suppression in retinal pigment epithelial cells [15]. However, YAP/TAZ can also promote autophagosome turnover in other cellular contexts [14], indicating that their effects on autophagy are context dependent.

Our findings further implicate YAP signaling in TRPV4 dependent regulation of endothelial autophagy. TRPV4 depletion altered the expression of genes involved in autophagy initiation, autophagosome formation, and maturation, whereas verteporfin partially reversed these transcriptional changes and restored LC3B abundance. Notably, verteporfin counteracted the downregulation of approximately 73% of the autophagy-related genes suppressed following TRPV4 depletion. Furthermore, the reciprocal enrichment patterns of autophagy, autophagosome assembly, and conserved YAP transcriptional signatures provide additional support for a relationship between TRPV4-dependent mechanotransduction, YAP-associated transcriptional activity, and regulation of the autophagy machinery. However, the persistent negative enrichment of the lysosomal gene set following verteporfin treatment suggests that restoration of autophagosome-associated responses may not necessarily reflect restoration of the entire autophagy pathway. Although YAP is well recognized for its role in endothelial proliferation and VEGFR2 dependent angiogenesis [18,19], our findings suggest an additional role in coordinating mechanotransduction with autophagy associated responses. Whether YAP directly regulates autophagy genes through TEAD dependent transcription or indirectly through metabolic signaling remains unclear. Moreover, verteporfin can affect autophagic cargo sequestration and p62 oligomerization independently of YAP inhibition [20,21]. Thus, genetic YAP/TAZ perturbation and direct measurements of autophagic flux will be necessary to establish pathway specificity.

In addition to YAP signaling, TRPV4 depletion reduced AMPK phosphorylation and increased mTOR phosphorylation, consistent with signaling changes unfavorable to autophagy induction. Rapamycin reversed these alterations, implicating AMPK/mTOR signaling in TRPV4 associated endothelial responses. The reciprocal enrichment of the mTORC1 signaling gene set following TRPV4 depletion and verteporfin treatment further suggests a potential relationship between YAP-associated transcriptional activity and AMPK/mTOR signaling. Because TRPV4 is a calcium permeable channel, calcium dependent activation of upstream kinases such as CaMKKβ may contribute to AMPK regulation [22]. The enhanced TRPV4-mediated calcium responses observed on stiff substrates provide a potential mechanistic explanation for the increased LC3B puncta intensity observed under these conditions. Loss of TRPV4-dependent calcium signaling may therefore impair AMPK-mediated autophagy-associated responses, particularly under increased matrix stiffness. Alternatively, YAP dependent transcriptional changes may influence metabolic signaling. Further studies are needed to determine whether these pathways operate independently or converge to regulate endothelial autophagy.

Our results also suggest a potential relationship between TRPV4 dependent autophagy signaling and VEGFR2 regulation. VEGFR2 trafficking and degradation are critical determinants of endothelial angiogenic responses [2,12,19]. In control endothelial cells, LC3B positive structures showed perinuclear association with VEGFR2, which was diminished by TRPV4 inhibition and restored by rapamycin. Similarly, TRPV4KO tumors exhibited reduced LC3B abundance and increased VEGFR2 expression, both of which were reversed by verteporfin. These findings raise the possibility that TRPV4 associated autophagy signaling influences VEGFR2 trafficking or turnover. However, direct autophagic degradation of VEGFR2 remains to be established. Previous studies demonstrating altered VEGFR dependent vascular responses following endothelial ATG5 deletion further support a functional connection between autophagy and receptor signaling [2].

Interestingly, TRPV4 deficiency enhanced the expression of angiogenesis associated genes while impairing endothelial network formation and promoting excessive vascular sprouting. Rapamycin improved network organization and suppressed exaggerated sprouting in TRPV4 deficient tissues. Verteporfin counteracted the upregulation of approximately 69% of the proangiogenic genes induced following TRPV4 depletion, suggesting that dysregulated YAP-associated signaling may contribute to the proangiogenic transcriptional phenotype of TRPV4-deficient endothelial cells. The reciprocal regulation of autophagy-related and proangiogenic genes further supports a potential functional relationship between these cellular processes. These findings suggest that TRPV4 associated autophagy signaling may coordinate angiogenic activity with vascular organization rather than simply promoting or inhibiting angiogenesis. This distinction may help explain how increased proangiogenic signaling can coexist with structurally abnormal vascular networks.

Our in vivo findings establish an important contribution of endothelial TRPV4 to tumor progression. Consistent with previous studies demonstrating enhanced tumor growth and abnormal vascular development following global or constitutive endothelial TRPV4 deletion [8,10,11,23], inducible endothelial specific deletion similarly accelerated tumor growth. These findings demonstrate that endothelial TRPV4 deficiency is sufficient to promote tumor progression. Furthermore, verteporfin reduced tumor burden in both global and inducible endothelial specific TRPV4 knockout mice, suggesting that pathways sensitive to verteporfin contribute to the tumor promoting effects of TRPV4 deficiency.

Tumors from global TRPV4KO mice exhibited increased vascular density and reduced pericyte coverage, consistent with an immature and disorganized vascular phenotype [8,10,11,23,24]. Verteporfin reduced vascular density and markedly increased pericyte coverage, suggesting improvement in structural features associated with vascular normalization. Preliminary observations in inducible endothelial specific TRPV4 knockout tumors showed similar trends, although additional studies are required for confirmation. The accompanying increase in LC3B abundance and reduction in VEGFR2 expression further suggest a potential association between autophagy related signaling and improved vascular organization. However, whether these structural changes translate into improved vascular perfusion, reduced permeability, or enhanced therapeutic delivery remains to be determined.

Several limitations warrant consideration. Changes in LC3B abundance and puncta do not directly establish altered autophagic flux, and verteporfin has biological effects beyond YAP inhibition. Furthermore, the precise relationship between TRPV4, YAP, AMPK/mTOR signaling, and VEGFR2 trafficking remains unresolved. Genetic manipulation of YAP/TAZ, direct autophagic flux measurements, and functional assessment of tumor vascular normalization will be important for defining the underlying mechanisms and therapeutic relevance.

## Conclusion

Collectively, our findings identify TRPV4 as a regulator of endothelial autophagy associated signaling and angiogenic organization through pathways involving YAP and AMPK/mTOR. TRPV4 deficiency is associated with altered LC3B abundance, increased VEGFR2 expression, abnormal vascular remodeling, and accelerated tumor growth. The ability of verteporfin and rapamycin to reverse distinct features of TRPV4 deficiency highlights the potential importance of mechanotransduction regulated autophagy signaling in maintaining vascular homeostasis and provides a framework for investigating therapeutic strategies targeting pathological tumor angiogenesis.

## Materials and methods

### Cell culture

Human microvascular endothelial cells (HMEC-1) were obtained from ATCC and maintained in complete medium containing MCDB-1 (Corning, USA), 10% fetal bovine serum, L-glutamine, 10 ng/mL human EGF, 1 μg/mL hydrocortisone, and 1% penicillin-streptomycin [7,12].

### Mouse models

All animal experiments were conducted under a protocol approved by the University of Toledo Institutional Animal Care and Use Committee. WT and global TRPV4KO mice were on a C57BL/6 background. Floxed controls and tamoxifen-inducible endothelial-specific TRPV4 knockout mice were also used to generate inducible endothelial knockout using CDH5ERT cre and characterized as explained previously [11].

### siRNA and plasmid transfection

HMEC-1 cells were transfected with TRPV4-targeting or non-targeting siRNA (50nM) (Dharmacon, USA) in Opti-MEM reduced-serum medium using siLentiFect (Bio-Rad, USA) for 48 h [7,12]. Knockdown was assessed by TRPV4 qPCR after 48 h. LC3-EGFP (Addgene), VEGFR2-mCherry (Addgene) was expressed using Effectene transfecting reagent.

### Calcium influx assay

HMEC-1 cells cultured on MatTek glass bottom dishes (MatTek, Ashland, MA, USA) were loaded with Fluo-4/AM (3 µM) for 20 min [7,12], and the calcium influx was monitored using a Leica confocal microscope. Cells were stimulated with a TRPV4 agonist, GSK1016790A (GSK101; 100 nM), in the presence and absence of a TRPV4 antagonist, GSK2193874 (GSK2-50nM). In the indicated experiments, cells were pretreated with TRPV4 antagonist GSK2 for 20 min.

### RNA isolation, qPCR, and RNA sequencing

Total RNA was isolated using the QIAGEN RNeasy kit according to the manufacturer’s instructions. RNA concentration and purity were assessed spectrophotometrically at A260 and by the A260/A280 ratio. One microgram of RNA was reverse-transcribed using the High-Capacity cDNA Reverse Transcription Kit (Thermo Fisher Scientific). qPCR was performed in triplicate using Platinum SYBR Green master mix and an Applied Biosystems real-time PCR system. Relative transcript abundance was calculated using the 2⁻ΔΔCt method with β-actin or GAPDH as reference genes [7,12]. RNA-seq was performed on HMEC-1 transfected with non-targeting control siRNA (siControl) or TRPV4-targeting siRNA (siTRPV4), with or without verteporfin treatment as indicated. Biological samples representing experimental groups including, siControl, siControl + verteporfin, siTRPV4, and siTRPV4 + verteporfin were subjected to RNA sequencing. Gene expression matrices were generated for downstream differential gene expression and pathway enrichment analyses to determine the contribution of TRPV4-YAP signaling to the regulation of endothelial autophagy and angiogenesis.

### Transcriptomic analysis and gene set enrichment analysis

Autophagy-related genes (n = 168) and genes associated with the positive regulation of angiogenesis (n = 163) were obtained from the Kyoto Encyclopedia of Genes and Genomes (KEGG; hsa04140) and Gene Ontology (GO:0045766), respectively. Mean FPKM values were calculated for each experimental group. Overlapping genes were visualized using Venn diagrams. Gene selection for Venn diagrams was based on the direction of changes in mean FPKM values. Heatmaps were generated using gene-wise Z-score normalization of mean FPKM values across the four experimental groups. Gene set enrichment analysis (GSEA) was performed using replicate-level FPKM values to compare siTRPV4 versus siControl and siTRPV4 + verteporfin versus siTRPV4. Genes with detectable expression in at least three samples were retained, and FPKM values were log₂-transformed using a pseudocount of 0.1. Genes were ranked using a Welch’s t-statistic. Enrichment analysis was performed for predefined gene sets associated with autophagy, autophagosome assembly, lysosomal function, positive regulation of angiogenesis, VEGFA-VEGFR2 signaling, the conserved YAP transcriptional signature, and mTORC1 signaling, obtained from KEGG, GO, Reactome, and the Molecular Signatures Database (MSigDB). Normalized enrichment scores (NES) and nominal p-values were calculated using 10,000 random gene-set permutations. Multiple comparisons were corrected using the Benjamini-Hochberg method, with a false discovery rate (FDR) of q < 0.05 considered statistically significant. Venn diagrams, heatmaps, and enrichment bubble plots were generated using Python.

### Matrix stiffness

HMEC-1 were cultured on stiffness-controlled hydrogels bound to 25-mm glass coverslips in six-well plates (Softslip 12, Matrigen, USA). To determine the effect of matrix stiffness on TRPV4-mediated calcium responses, HMEC-1 cells were cultured on hydrogels with elastic moduli of 8, and 50 kPa and stimulated with the selective TRPV4 agonist GSK1016790A (100 nM). Intracellular calcium responses were monitored using Fluo-4/AM fluorescence imaging. To investigate the role of TRPV4 in stiffness-dependent regulation of endothelial autophagy and YAP signaling, HMEC-1 cells transfected with control or TRPV4-targeting siRNA were cultured on hydrogels with elastic moduli of 8 or 50 kPa, followed by immunofluorescence analysis of LC3B puncta and YAP subcellular localization.

### Immunofluorescence and confocal imaging

HMEC-1 cells transfected with siRNA and/or LC3-EGFP were cultured on coverslips and fixed in 4% paraformaldehyde. Cells were permeabilized with 0.1% Triton X-100 for 15 min and washed three times in PBS. Primary antibodies against LC3B (1:100, cellsignaling technologies, USA) and YAP (1:100, Santacruz Biotechnology, USA) were incubated overnight at 4°C, followed by appropriate secondary antibodies for 1 h. Coverslips were washed and mounted in Fluoromount containing DAPI. Images were acquired using a Leica multiphoton laser-scanning microscope.

### Capillary tube formation

HMEC-1 cells were transfected with control or TRPV4 siRNA for 48 h, trypsinized, resuspended in serum-free medium, and exposed to rapamycin (100 nM) for 30 min where indicated. Cells were plated on Matrigel and incubated for 6 h. Capillary-like networks were imaged by light microscopy and analyzed using ImageJ [25].

### Ex vivo vascular sprouting

Aortic explants of 1mm from WT and global TRPV4KO mice were compared with TRPV4KO explants treated with rapamycin, and sprouting area was quantified as published earlier [23].

### Syngeneic tumor model and tumor vascular analysis

LLC cells (1 × 10^6^) were implanted subcutaneously in the flank of WT, TRPV4KO mice, inducible endothelial TRPV4 knockout and floxed control as previously described [8,10–12,23]. The figure schematic indicates tamoxifen (40 mg/kg food for two weeks and followed one week wash out period) and verteporfin treatment every other day beginning on day 8, with collection on day 21. On day 21, tumors were collected and frozen in optimal cutting temperature compound (Tissue-Tek). Sections (5 μm) from central and peripheral tumor regions were fixed in ice-cold acetone for 20 min, washed in TBS and incubated overnight with anti-CD31 (1:100, Thermo Fisher Scientific) and anti-NG2 (1:100, sigma aldrich). After three 5-min TBS washes, sections were incubated for 1 h with appropriate Alexa Fluor 488- or 594-conjugated secondary antibodies and mounted with DAPI. Images were acquired using confocal microscope and analyzed in ImageJ. NG2-associated CD31-positive vessels were expressed relative to CD31-positive vessels.

### Immunoblotting

After cell treatments, EC were rinsed twice in ice-cold PBS and collected from culture plates by scraping. Cells were lysed in ice-cold TritonX-100 cell lysis buffer (50 mM Tris-HCl, 150 mM NaCl, 1% Triton X-100, and 5 mM EDTA (Boston BioProducts, Cat. No. BP-117, MA, USA), 1× Halt protease and phosphatase inhibitor cocktail (Thermofischer scientific, USA) for 30 min, and soluble lysate fractions were clarified by centrifugation at 20,000 × g for 10 min at 4°C. Protein concentrations were determined with Pierce™ BCA Protein Assay Kit. Twenty micrograms of protein per well were loaded in SDS-PAGE (4-20% pre-cast gels Bio-Rad) and transferred to PVDF membrane (Merckmillipore, USA). After blocking 5% milk in TBS-T buffer for 1h, the membranes were incubated with the primary antibodies LC3B, pYAP (S127), YAP, GAPDH (1:1000, Cell signaling technologies, USA) overnight at 4°C in 5% BSA and 0.1% Tween-20 in TBS. Following the incubation, all membranes were washed twice in TBS-T buffer prior to incubation with the appropriate horseradish peroxidase (HRP)-conjugated secondary antibodies (IgG) (1:5,000, Cell signaling technologies, USA). The bands were visualized using Immobilon Forte Western HRP substrate (Merck) and acquired using chemiluminescence imaging system (Azure biosystems, 500, USA). The band intensities were quantified using Image J software (National Institutes of Health). Antibodies used in this study are listed in the reagent table.

### Statistical analysis

Data were analyzed using GraphPad Prism 8.0. The manuscript specifies mean ± SD, two-tailed one-sample t tests for normalized comparisons, two-tailed unpaired t tests for two groups, and one- or two-way ANOVA for multiple groups respectively. Statistical significance was defined as p < 0.05. Asterisks indicate p < 0.05, p < 0.01, p < 0.001, and p < 0.0001, respectively; ns, not significant.

## Acknowledgements

We thank the Imaging Core of the Integrated Core Facilities (ICF) at The University of Toledo for providing access to microscopy instrumentation and technical assistance with image acquisition. We also thank the Department of Laboratory Animal Resources (DLAR) staff for their support with animal care and experimental studies.

## Author contributions

VK, and CKT conceived and designed the study. VK developed experimental protocols and performed experiments, including animal studies, echocardiography, and data acquisition. VK performed molecular, cellular assays, as well as drafted and revised the manuscript. NK assisted with animal experiments, molecular analyses, and data collection. SP contributed to data interpretation, scientific discussions, and critical revision of the manuscript. CKT supervised the project, secured funding, verified the integrity and accuracy of the data, and critically drafted, edited and revised the manuscript. All authors reviewed, edited, and approved the final version of the manuscript.

## Funding

This work is supported by NIH (R01 HL148585), AHA: TPA, BTPA, IPA (AHA-TPA-971237; 25TPA1473648, 26BPTA1622829, 26IPA1621653), and start-up funds from the University of Toledo to CK; National Institute of Health R01 AI144115, R01HL178459 to SP and Career Development Grant from American Heart Association 26CDA1587519 to VK.

## Data availability

The data to support the findings of the present study are available from the corresponding author upon reasonable request.

## Ethics approval

Animal experiments were approved by the University of Toledo Institutional Animal Care and Use Committee-400203.

## Competing interests

The authors declare no conflict of interests

## AI-assisted writing

During preparation of this manuscript, the authors used Co-pilot and ChatGPT to assist with language editing and manuscript organization.

## Notes

### Competing Interest Statement

The authors have declared no competing interest.

