## Supplementary Information for "Endothelial TRPV4 couples mechanotransduction and autophagy to restrain pathological angiogenesis"

Tel: 419-383-4253

E-mail: charles.thodeti@utoledo.edu

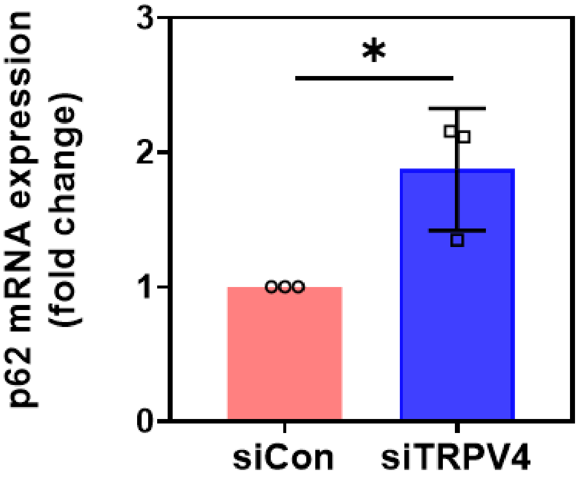


**Fig. S1. TRPV4 depletion increases SQSTM1/p62 mRNA expression in human endothelial cells**

Quantification of SQSTM1/p62 mRNA expression in HMEC-1 cells transfected with control (siCon) or TRPV4-targeting siRNA (siTRPV4). Relative mRNA expression is presented as fold change compared with siCon. Three data points per group are represented independent experiments. Two-tailed one-sample t-test and each replicate was normalized to endogenous control GAPDH control. *$p < 0.05$.

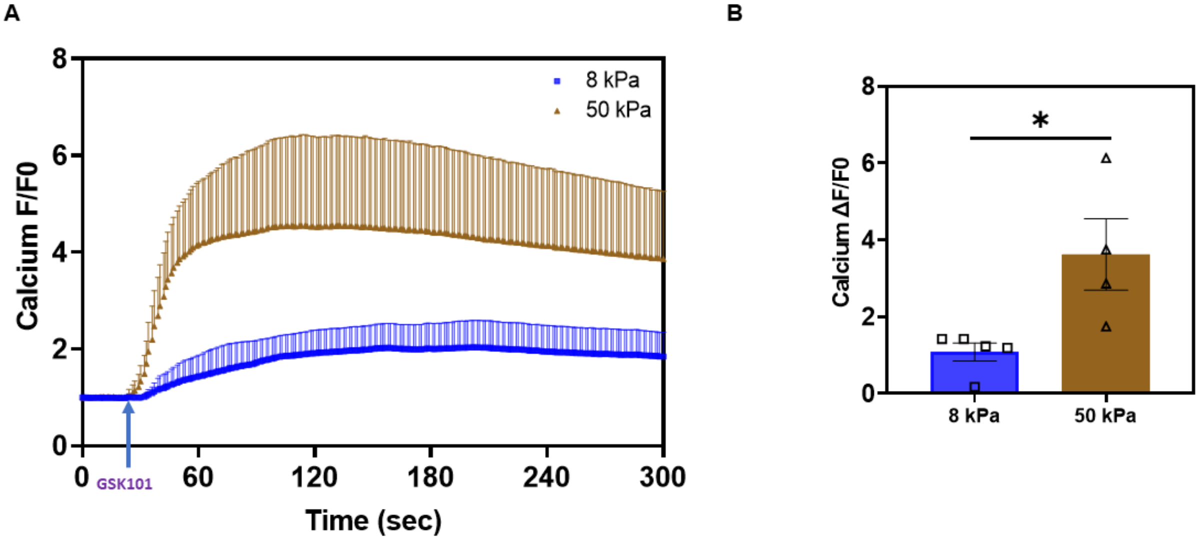


**Fig. S2. Extracellular matrix stiffness regulates TRPV4-mediated calcium responses in human endothelial cells**

A. GSK1016790A (GSK101)-induced intracellular $Ca^{2+}$ responses in HMEC-1 cells cultured on substrates with different elastic moduli of 8, and 50 kPa. Calcium fluorescence is expressed relative to baseline fluorescence ($F/F_0$). b Quantification of GSK101-induced intracellular $Ca^{2+}$ responses ($\Delta F/F_0$) under the indicated matrix stiffness conditions. One-way ANOVA followed by Bonferroni’s multiple comparisons test. **$p < 0.01$; ns, not significant.

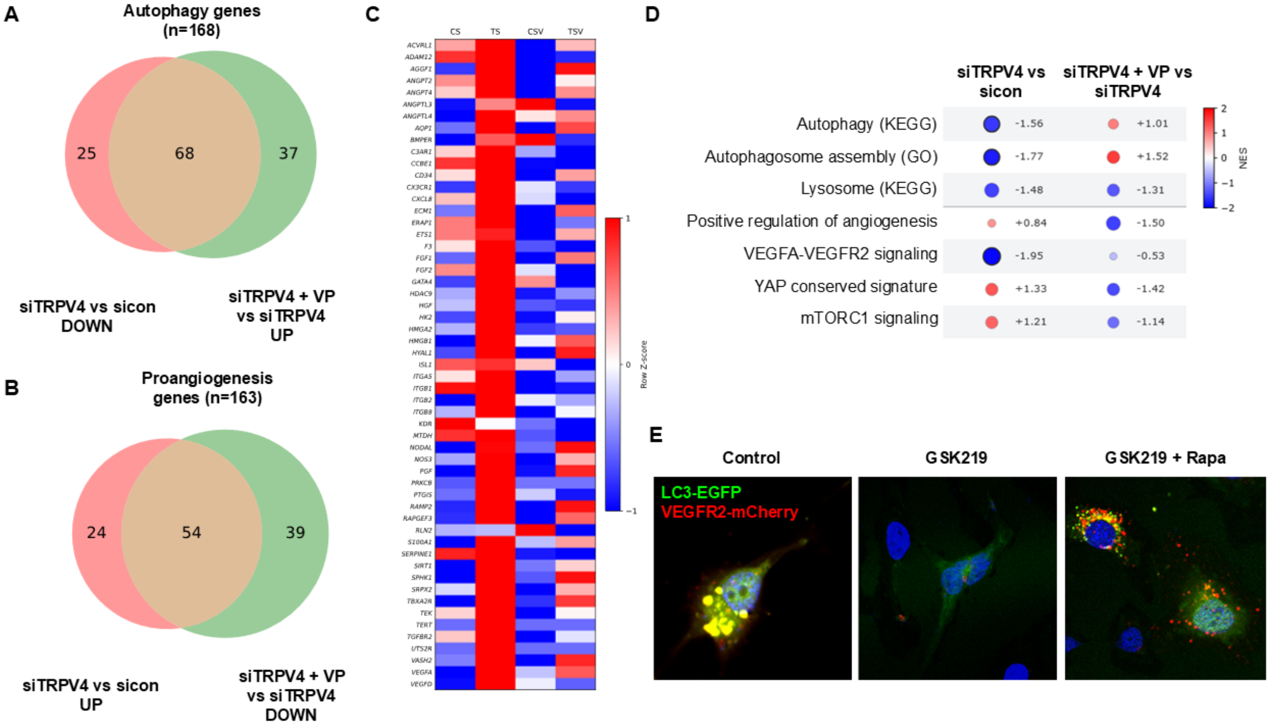


**Fig. S3. TRPV4-dependent regulation of autophagy- and angiogenesis-related gene expression and the perinuclear association of LC3 with VEGFR2.** (A) Venn diagram showing the overlap between autophagy-related genes downregulated following TRPV4 depletion and upregulated following verteporfin (VP) treatment in TRPV4-depleted HMEC-1 cells. (B) Venn diagram showing the overlap between proangiogenic genes upregulated following TRPV4 depletion and downregulated following VP treatment. Gene selection was based on directional changes in mean FPKM values. (C) Heatmap showing the relative expression of selected proangiogenic genes, including KDR (VEGFR2), in siControl (CS), siTRPV4 (TS), siControl + VP (CSV), and siTRPV4 + VP (TSV) endothelial cells. Gene expression is presented as row-wise Z-scores. (D) Gene set enrichment analysis (GSEA) showing normalized enrichment scores (NES) for autophagy-, angiogenesis-, YAP-, and mTORC1-associated gene sets following TRPV4 depletion and subsequent VP treatment. Red and blue indicate positive and negative enrichment, respectively. Bubble size represents the Benjamini–Hochberg-adjusted p-value, with larger bubbles indicating lower adjusted pvalues. Dark outlines indicate FDR $q < 0.05$. RNA-seq analyses were performed using three biological replicates per group. (E) Representative fluorescence images of HMEC-1 cells expressing LC3-EGFP (green) and VEGFR2-mCherry (red) following treatment with vehicle, the TRPV4 antagonist GSK2193874 (GSK219), or GSK2193874 plus rapamycin (Rapa). Nuclei are counterstained with DAPI (blue). Overlapping LC3 and VEGFR2 fluorescence is indicated in yellow. Scale bar: 25 µm.

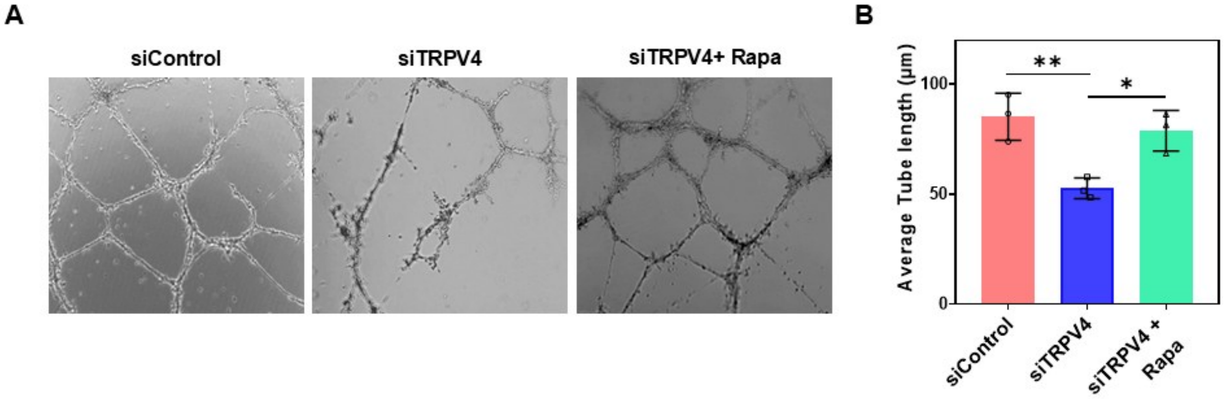


**Fig. S4. Rapamycin improves capillary-like network formation in TRPV4-depleted endothelial cells**

A. Representative phase-contrast images showing capillary-like network formation by HMEC-1 cells transfected with control or TRPV4-targeting siRNA, with or without rapamycin treatment. B. Quantification of average tube length (µm). Each data point represents three independent experiments. One-way ANOVA followed by Bonferroni’s multiple comparisons test. *$p < 0.05$, **$p < 0.01$.

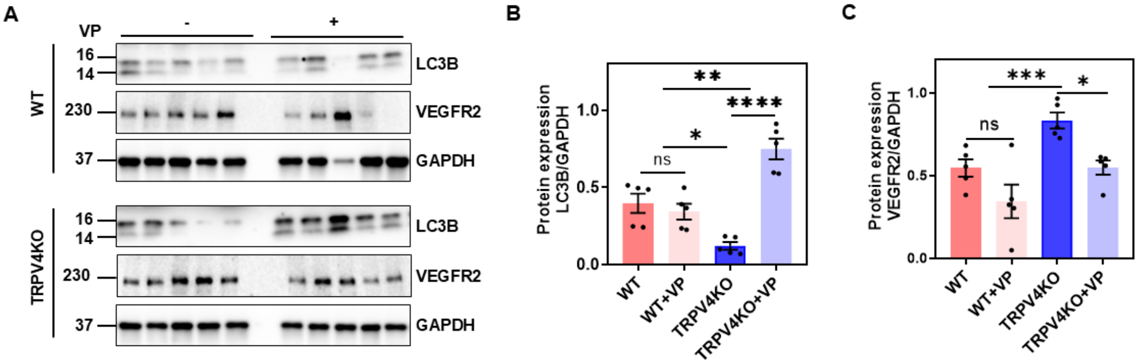


**Fig. S5. Verteporfin restores LC3B abundance and reduces VEGFR2 expression in tumors from TRPV4 knockout mice.**

A. Representative immunoblots showing LC3B, VEGFR2, and GAPDH protein expression in tumor lysates obtained from WT and TRPV4KO mice treated with vehicle or verteporfin (VP). B and C. Densitometric quantification of LC3B and VEGFR2 protein expression normalized to GAPDH, respectively. Two-way ANOVA followed by Bonferroni’s multiple comparisons test. $*p < 0.05$, $**p < 0.01$, $***p < 0.001$, $****p < 0.0001$; ns, not significant.
